# *M. tuberculosis* ClpS adaptor binds the oxidative-stress regulator AosR: insights from native and hydrogen-deuterium exchange mass spectrometry

**DOI:** 10.64898/2026.11.26.769562

**Authors:** Jenna N. C. Harris, Aizaz Humayun, S. Quinn W. Currie, Taylor J. B. Forrester, Robert W. Harkness, Siavash Vahidi

## Abstract

Survival of *Mycobacterium tuberculosis* (*Mtb*) within the host depends on regulated protein degradation by the caseinolytic protease (Clp) system. In many bacteria, the adaptor ClpS directs N-end rule substrates to the ClpAP protease, but mycobacteria lack ClpA, leaving the role of *Mtb* ClpS unclear. We noticed that the *Mtb* gene encoding ClpS overlaps with *aosR*, which encodes a redox-responsive transcription factor that drives cysteine biosynthesis under oxidative stress, and asked whether the two proteins interact. AlphaFold3 predicts confidently that ClpS and AosR form a 1:1 heterodimer through an extensive interface burying 1,400 Å^2^ of surface area. Native mass spectrometry and isothermal titration calorimetry confirmed a 1:1 complex with a dissociation constant of 0.22 µM. Hydrogen-deuterium exchange mass spectrometry revealed changes in structural dynamics in both proteins at the predicted binding interface, validating the AlphaFold3 model. The ClpS–AosR interface overlaps, but does not occlude, the N-degron-binding pocket of ClpS, indicating that AosR engages ClpS as a protein partner rather than as a canonical N-end rule substrate. Comparative structural analysis indicates this binding mode is specific to actinomycetota ClpS, whose shortened α3 helix accommodates AosR, implying the interaction co-evolved within the phylum. These data establish AosR as a direct binding partner of ClpS and reveal a previously unrecognized link between the mycobacterial Clp adaptor and the oxidative-stress response. Our findings define testable hypotheses for how ClpS shapes AosR and the oxidative-stress response, and show how structure prediction and structural mass spectrometry can uncover protein-protein interactions in previously disparate pathways.

## Introduction

Tuberculosis (TB), caused by the bacterium *Mycobacterium tuberculosis* (*Mtb*), remains the deadliest infection attributable to a single pathogen (1). The continued spread of drug-resistant strains makes it increasingly difficult to treat (1). This resilience reflects the ability of *Mtb* to survive within host macrophages, where it must withstand oxidative and nitrosative stress, nutrient limitation, and other assaults (2). Understanding the molecular mechanisms through which *Mtb* senses and adapts to these pressures is central to understanding its physiology and persistence. Central to this adaptability is regulated protein degradation, carried out in most bacteria by the caseinolytic protease (Clp) system (3). The Clp system shapes the intracellular proteome by selectively degrading substrates that range from regulatory proteins controlling key pathways to proteins damaged by the host immune response (3–5). Through this post-translational control, the Clp system allows the pathogen to respond rapidly to its environment and to withstand external stress, making it essential for both viability and virulence (6–9). Because disrupting this machinery is lethal, the Clp system is also a validated antibacterial target (10). For example, acyldepsipeptides (ADEPs) kill *Mtb*, including dormant persisters, by dysregulating the ClpP1P2 protease, while the natural products lassomycin, ecumicin, and rufomycin act through the ClpC1 unfoldase (7, 11–14).

In *Mtb*, the Clp system comprises a tetradecameric protease, ClpP1P2, and two chaperone AAA+ unfoldases, ClpX and ClpC1, all of which are essential for viability (3, 6). The protease is formed by the stacking of two heptameric rings, ClpP1 and ClpP2, sequestering the active sites to a central proteolytic chamber where specific protein substrates are degraded (5, 15). Substrates are first engaged by the AAA+ chaperone unfoldases, by which they are linearized and translocated into the protease using energy from ATP hydrolysis (3, 6). Beyond unfolding and translocation, the AAA+ unfoldases also determine which substrates are degraded (9, 15). Substrate selection is further refined by adaptor proteins that deliver specific substrates to the AAA+ unfoldase or shield them from it. One of the best characterized adaptors is ClpS, the recognition factor of the N-end rule pathway, in which a destabilizing N-terminal residue of its cognate substrates, most often Phe, Leu, Trp, or Tyr, acts as an N-degron that engages the adaptor (16–18). In *Escherichia coli*, ClpS delivers the substrate to the ClpA-bound protease ClpAP, docking onto the unfoldase at a site distinct from its own substrate-binding pocket (16, 19, 20). Conversely, ClpS also suppresses the degradation of ssrA-tagged substrates, polypeptides that stalled ribosomes tag at their C terminus (AANDENYALAA in *E. coli*) to mark them for destruction (9, 15). In this way, ClpS raises ClpAP selectivity for N-end rule substrates while suppressing the turnover of ssrA-tagged and other substrates (17, 20, 21).

Although ClpS is conserved in *Mtb*, the ClpA unfoldase that it partners with in *E. coli* is absent from mycobacteria, raising the question of how, and with which partner, ClpS operates in mycobacteria (16). Recent work shows that it functions with ClpC1 in place of ClpA. *Mtb* ClpS supports ClpC1-dependent degradation of an N-end rule substrate (9) in vitro, and *Mycolicibacterium smegmatis* ClpS binds the canonical primary destabilizing residues (Leu, Phe, Tyr, Trp) and directs them to the ClpC1P1P2 protease (9). N-degron binding rigidifies a loop beside the binding pocket and strengthens the ClpS-ClpC1 interaction ∼30-fold, allowing cells to prioritize N-degron proteolysis when such substrates accumulate (16, 22). Unlike the essential ClpP1P2 core, however, ClpS is dispensable for growth and is not itself an established drug target. The N-degron and predicted ClpC1-binding surfaces of ClpS are well conserved between *E. coli* and *Mtb*, yet much of the remaining ClpS surface is variable (16). This variability led us to ask whether mycobacterial ClpS has acquired additional roles, and in particular, whether it engages partners beyond the Clp proteolytic machinery.

One notable feature of the *clpS* locus is its genomic context. *clpS* (*Rv1331*) partially overlaps with the adjacent gene *aosR* (*Rv1332*) (23, 24). AosR (actinomycete-specific oxidative-stress response regulator) is a redox-responsive transcription factor that protects *Mtb* against host-derived oxidative and nitrosative stress by driving the transcription of the CysM-dependent non-canonical cysteine biosynthesis pathway encoded by the downstream *mec–cysO–cysM* genes (25). Under oxidative stress, formation of a disulfide bond in its N-terminal redox-sensing CxxxC motif drives AosR to partner with the sigma factor SigH and activate this pathway (25). This motif is encoded in the overlapping region of *aosR*. Here, we combine the latest deep learning-based structure prediction tools with structural mass spectrometry to show that ClpS engages the redox regulator AosR directly, and we map how the two proteins interact. The unexpected formation of this complex suggests that, beyond its established role as a proteolytic adaptor, mycobacterial ClpS may be implicated in the oxidative-stress response.

## Results

### AlphaFold3 predicts a high-confidence 1:1 ClpS–AosR complex

To investigate the possibility of an unreported ClpS function, we first examined the gene neighbourhood of *Rv1331* (*clpS*), revealing a 41-bp overlap with the neighbouring *Rv1332* (*aosR*) gene, with the two genes read in different reading frames (Fig. 1A and S1). The overlapping region of *aosR* encompasses the sequence encoding two cysteine residues of the redox-sensing CxxxC motif, whose oxidation forms an intramolecular disulfide that switches on AosR transcriptional activity (25). The two genes lie within an 11-gene operon that also encodes Mec, CysO, and CysM, which together form the CysM-dependent non-canonical cysteine biosynthesis pathway that AosR promotes (Fig. 1A) (25). In bacteria, overlapping open reading frames are typically co-transcribed and translationally coupled, and their products frequently act in the same pathway or physically interact (23, 24). The overlap between *clpS* and *aosR* therefore suggests that the two genes are co-expressed and raises the possibility of functional interplay between their products. We therefore used AlphaFold3 (AF3) to predict whether this may be the case (26). We first predicted the structures of ClpS and AosR in isolation. For the ClpS monomer, AF3 yielded high predicted local distance difference test (pLDDT) scores (>90) and low predicted aligned error (PAE; <5 Å) throughout the folded C-terminal domain (residues 28-101), indicative of high confidence (Fig. S2A). At the N terminus (residues 1-27), we observed low pLDDT (<50) and high PAE (∼30 Å), characteristic of an intrinsically disordered region. A disordered N-terminal extension is a conserved feature of ClpS homologues. It is dispensable for N-degron binding but required for substrate delivery to ClpAP in Gram-negative bacteria (18–20). Across five unique seeds, the folded C-terminal domain was essentially invariant (backbone RMSD < 0.08 Å), whereas the disordered N terminus adopted variable arrangements, as expected for an intrinsically disordered region (Table S1). For AosR, AF3 predicted the N terminus (residues 1-26) to be disordered with similarly low pLDDT and high PAE values (Fig. S2B). The ordered C-terminal domain (residues 27-218) shows primarily high pLDDT and low PAE, excluding residues 67-126, which show a decrease in pLDDT (∼70) and increased PAE. This region comprises the N-terminal half of a bent α-helix, as well as a loop. As for ClpS, the folded C-terminal domain of AosR was essentially invariant across five unique seeds (backbone RMSD < 0.19 Å), whereas the N-terminus was expectedly variable (Table S1). We next modelled ClpS and AosR together at several stoichiometries (1:1, 2:1, 1:2, 2:2), of which the 1:1 complex yielded the highest-confidence prediction (Fig. 1B–D, Table S2). pLDDT and PAE of ClpS_AosR-bound_ were similar to those of monomeric ClpS (Fig. 1B and 1D). AosR_ClpS-bound_, in contrast to its monomeric prediction, showed a widespread increase in pLDDT and decreased PAE (i.e. higher confidence) throughout the ordered C-terminal domain, most notably in the lower-confidence region (residues 67-126) of the apo model (Fig. 1C and 1D).

**Figure 1.**
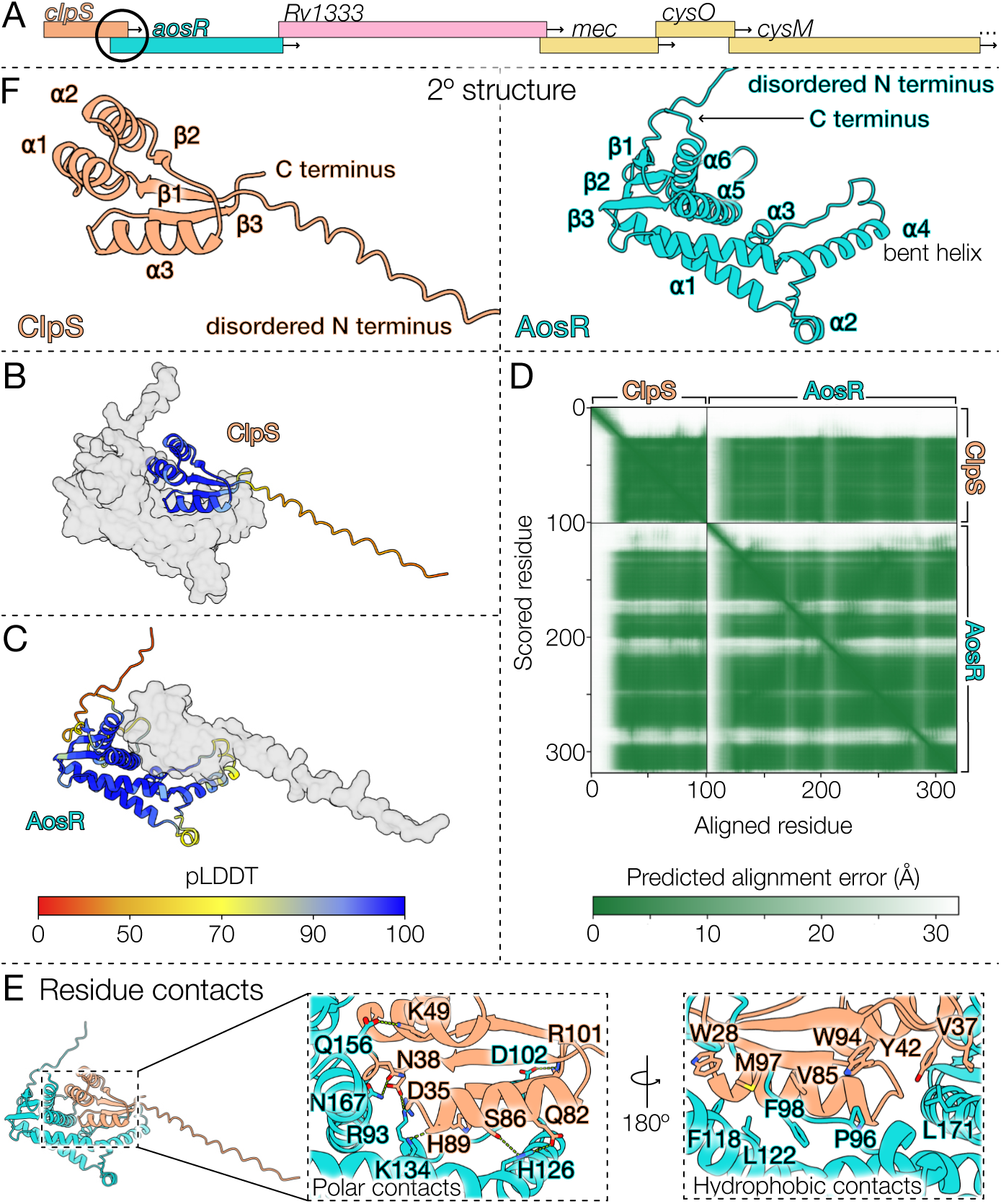
Co-expression of *clpS* and *aosR* genes suggests a novel protein-protein interaction corroborated by a confident AlphaFold3 prediction. *A*, *clpS* and *aosR* genes are located in an 11-gene operon that additionally includes *mec*, *cysO*, and *cysM* of the critical CysM-dependent non-canonical cysteine biosynthesis pathway that is promoted by AosR. *B-D*, AlphaFold3 predicts a high-confidence interaction between ClpS and AosR. Predicted Local Distance Difference Test (pLDDT) scores are mapped onto the predicted ClpS (*B*) and AosR (*C*) structures (cartoon) in accordance with the pLDDT colour bar (bottom), with binding partners shown as gray surfaces. *D*, Predicted Alignment Error (PAE) is plotted for ClpS and AosR sequences aligned against one another. *E,* Contacts that may stabilize the ClpS-AosR interaction. Examples of polar and hydrophobic contacts with predicted involvement in binding are shown. *F*, labelled secondary structural elements of ClpS (left) and AosR (right).

We next characterized the predicted ClpS–AosR interface using bioinformatic tools (27–29). The predicted interface buries approximately 1,400 Å² of surface area, with an estimated free energy change upon complex formation (ΔG) of −48 ± 1.5 kJ mol^-1^ (as determined by PISA; Table S3) (28). This interface comprises a network of 115 intermolecular contacts, including roughly 15 interchain hydrogen bonds, localized to four major clusters (Fig. 1E) (27, 29). The first cluster involves the β1-α1 loop and α1 of ClpS (residues 35-49) and α5 of AosR (residues 156-181). The second cluster occupies the same region of ClpS and contacts α6 of AosR (residues 200-215). These two clusters comprise both hydrophobic and electrostatic interactions (Fig. 1E). The third cluster involves ClpS α3 (residues 78-92) and AosR α4 (residues 118-134). This AosR region is centered around a proline kink in α4, creating a bend in the helix that shapes the AosR surface predicted to contact ClpS. The fourth cluster is similarly localized to α3 of ClpS, extending slightly into the α3-β3 loop (residues 85-101), and interacts with the α3-α4 loop of AosR (residues 93-105), coinciding with the low-confidence region observed in the AF3 prediction (Fig. 1C and S2B). Interactions in this region are primarily electrostatic. The predicted interface overlaps with the N-degron binding site of ClpS at residues Asp35 and Asn38, which line the binding pocket, although the entrance to the pocket itself is not obstructed in these predictions (Fig. S3A). It additionally overlaps with the predicted ClpC1 binding interface at Glu82, but the binding surface area similarly remains unobstructed (Fig. S3B) (16, 27, 29). Taken together, our *in silico* analyses predict that ClpS and AosR form a 1:1 heterodimer through an extensive interface, and that the AosR model is predicted with higher confidence when docked against ClpS.

### Native MS shows that ClpS and AosR form a 1:1 complex

Encouraged by the confidence of the AF3 complex structure prediction, we used native mass spectrometry (MS) with nano-electrospray ionization (nano-ESI) to test whether ClpS and AosR form a complex and to experimentally determine its stoichiometry. Native MS is widely used to characterize protein-ligand and protein-protein interactions (30, 31), where intact proteins and their noncovalent assemblies are transferred from a volatile, non-denaturing buffer into the gas phase, with their masses reporting on subunit composition and stoichiometry (30, 32, 33). Under carefully controlled conditions, gas-phase ions largely retain the noncovalent interactions present in solution.

To simplify our analyses, we designed two truncated constructs, ClpS^ΔN^ (Δ1-23 ClpS) and AosR^ΔN^ (Δ2-16 AosR), that excluded the disordered N termini of each protein, as these regions have no predicted involvement in binding, according to our AF3 predictions (Fig. 1B-E). We recorded native mass spectra of ClpS^ΔN^ and AosR^ΔN^ individually and as an equimolar mixture (Fig. 2). The mass spectrum of ClpS^ΔN^ showed a narrow charge state distribution centred on the 5+ charge state, with minor populations of the 4+ and 6+ charge states. Deconvolution revealed a single species of ∼8.9 kDa, consistent with the mass of monomeric ClpS^ΔN^ (Fig. 2A) (31). Similarly, AosR^ΔN^ yielded a charge state distribution centred on the 9+ charge state that deconvoluted to a single species of 22.2 kDa, corresponding to monomeric AosR^ΔN^ (Fig. 2B). We did not detect homo-oligomers of either protein. Notably, AlphaFold models *Mtb* ClpS as a confident homodimer (Fig. S4), and a prior study reported AosR to be dimeric in solution (25). Yet our native MS data show both proteins to be monomeric under these conditions, underscoring that structure predictions and earlier reports still require direct experimental validation. The spectrum of the equimolar mixture contained the charge-state distributions of free ClpS^ΔN^ and AosR^ΔN^, together with a new distribution between 2,500 and 3,200 *m/z* that was absent from the spectra of the individual proteins (Fig. 2C). Deconvolution of this spectrum revealed a third species of 31.1 kDa, in agreement with the expected mass of a 1:1 ClpS^ΔN^–AosR^ΔN^ complex. We assigned the new distribution to the 10+ to 12+ charge states of this complex. Taken together, our native MS data show that ClpS^ΔN^ and AosR^ΔN^ are each monomeric in isolation and together form a complex with 1:1 stoichiometry, in agreement with the AF3 prediction.

**Figure 2.**
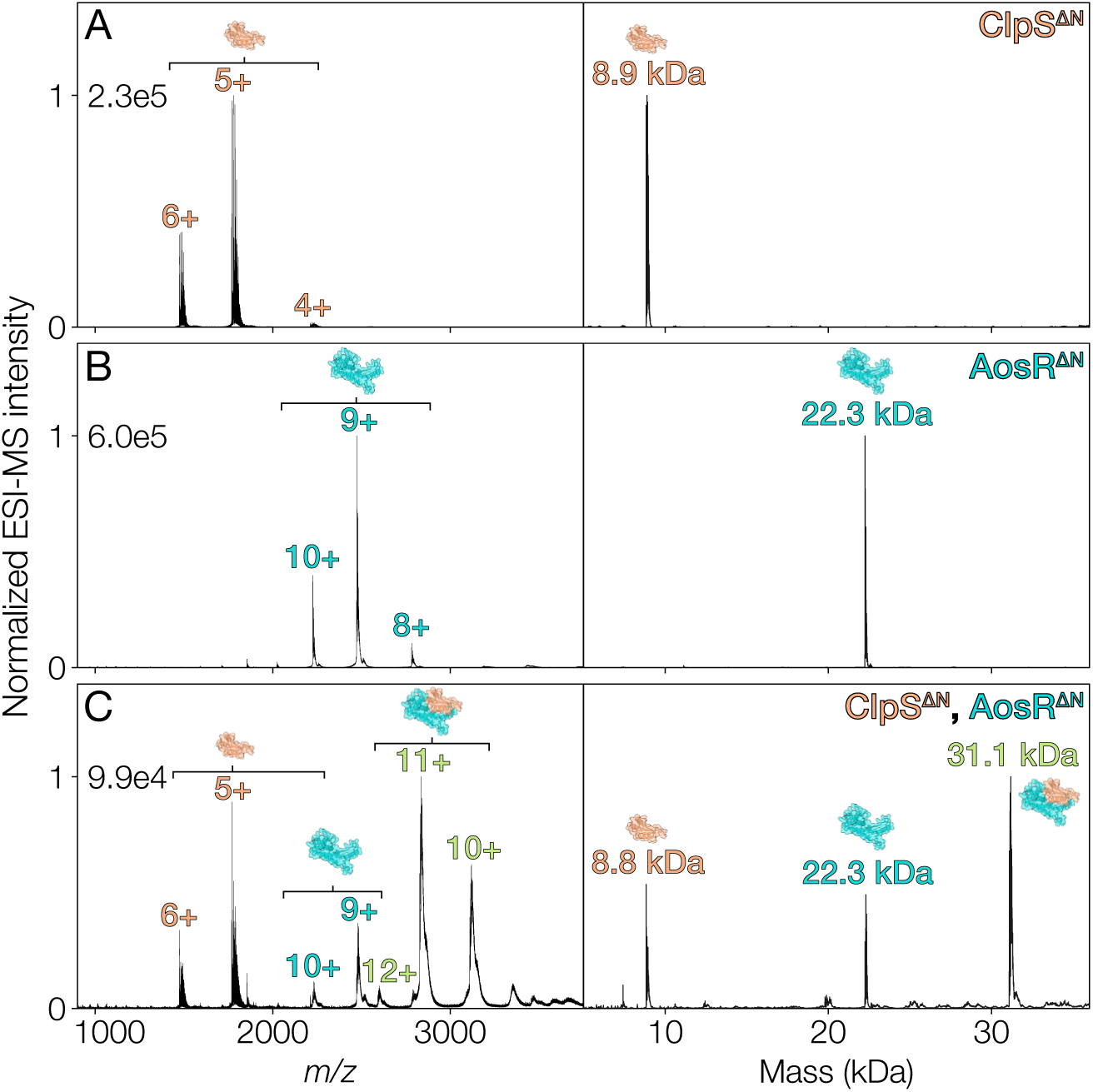
Nano-ESI native MS demonstrates ClpS-AosR complex formation. Truncated ClpS and AosR constructs (ClpS^ΔN^ and AosR^ΔN^) were analyzed individually (*A*, *B*) and in a mixture (*C*). The left-hand side plots display raw mass spectra and are normalized to the highest intensity peak in each spectrum. Absolute intensity of the base peak is indicated in the top left corner. Charge states from all molecular species are annotated in each spectrum. To the right of each raw spectrum, the corresponding deconvoluted spectrum is displayed and annotated.

### ClpS binds AosR with sub-micromolar affinity

Next, we performed isothermal titration calorimetry (ITC) using the truncated constructs to quantify the binding energetics of the ClpS–AosR complex (Fig. 3). ITC measures the heat released or absorbed upon binding and thereby yields the dissociation constant (*K*_d_), binding enthalpy (ΔH), and stoichiometry (*n*) directly, from which ΔG and TΔS of the interaction can be calculated (34). We titrated ClpS^ΔN^ into AosR^ΔN^ in triplicate and fitted the data globally to a single-site binding model in which *K*_d_ and ΔH were shared across replicates. *n* was optimized for each experiment to account for minor concentration differences (Fig. 3A). The global fit described all three titrations well (reduced χ^2^ = 1.44), yielding a *K*_d_ of 0.22 [0.15, 0.32] µM and a ΔH of −35.3 [−37.0, −33.8] kJ mol^-1^, where values in square brackets denote 95% confidence intervals (Fig. 3B, C, E). The average of the fitted stoichiometries was 0.88 [0.74, 1.01] (Fig. 3A,E), consistent with the 1:1 complex observed by native MS (Fig. 2C). From *K*_d_ and ΔH, we calculated a binding free energy (ΔG) of −38.0 kJ mol^-1^ and an entropic contribution (−TΔS) of −2.7 kJ mol ^-1^ at 25 °C, indicating that complex formation is predominantly enthalpy driven. Collectively, our ITC data agree well with our MS analyses, showing that ClpS^ΔN^ binds AosR^ΔN^ with sub-micromolar affinity and confirming a 1:1 stoichiometry.

**Figure 3.**
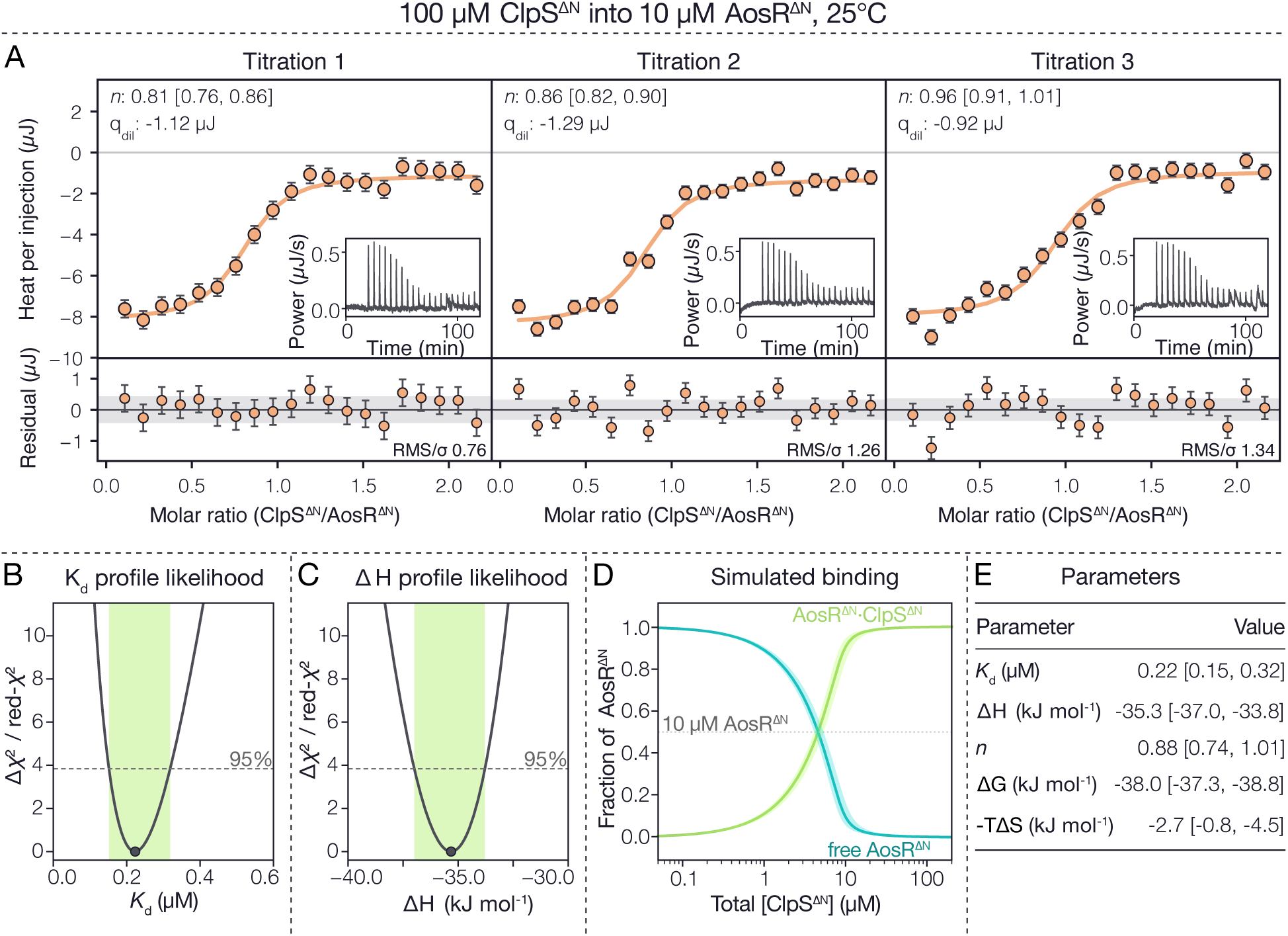
Characterization of the ClpS^ΔN^-AosR^ΔN^ interaction by ITC. *A*, Three titrations of 100 µM ClpS^ΔN^ into 10 µM AosR^ΔN^ at 25 °C were performed and fitted globally to a 1:1 binding model with shared *K*_d_ and ΔH, and an independently fitted *n* for each titration. The dilution heat of each titration (*q*_dil_, mean of the last six injections) was subtracted, and no injections were excluded. Error bars are ± σ, the per-injection noise estimated from the scatter of each titration’s last eight injections about a linear trend; σ was used to weight the data points in the fit. 95% confidence intervals for fitted *n* values are shown in square brackets. Insets show the baseline-corrected raw thermograms. *B, C* Profile likelihoods for the global *K*_d_ (*B*) and ΔH (*C*) plotted as Δχ^2^ normalized by the reduced χ^2^ (1.44); shaded regions mark the 95% confidence intervals and dashed lines denote the Δχ^2^ = 3.84 threshold from which these were estimated. *D*, Fraction of AosR^ΔN^ bound (green) and free as a function of total [ClpS^ΔN^], simulated at 10 µM AosR^ΔN^ (cyan) from the globally fitted *K*_d_ and the mean n. The shaded bands span the 95% confidence intervals of *K*_d_ and the mean *n*. *E*, Optimal parameters obtained from the global fits. *n* is the mean of the values extracted for the three titrations in the global fit; all parameters are shown with 95% confidence intervals.

### HDX-MS supports the AF3-predicted structures of ClpS and AosR

We next used hydrogen/deuterium exchange mass spectrometry (HDX-MS) to validate the AF3-predicted structures of ClpS and AosR, by mapping their binding interface in solution. HDX-MS is widely used to study protein structure and dynamics (30), as a protein’s exchangeable hydrogens interconvert with those of the solvent and therefore site-specific differences in this process provide a readout for identifying regions of structure or disorder. Diluting the protein into a deuterium-based buffer makes this ongoing exchange measurable, as labile hydrogens are progressively replaced by deuterium (35). The backbone amide hydrogens are especially informative reporters of protein conformational dynamics, as their HDX rate is governed primarily by hydrogen bonding and by solvent accessibility (35, 36). Disordered regions undergo HDX rapidly, whereas stable hydrogen-bonded secondary structure elements exchange slowly (37). HDX quenching by acidification followed by proteolytic digestion prior to LC-MS analysis localizes deuterium uptake to specific segments of the protein as a function of D_2_O exposure time (35, 37).

We first conducted bottom-up continuous labelling HDX-MS experiments using full-length ClpS and AosR in isolation. Our peptide mapping workflow generated 52 ClpS peptides with measurable deuterium uptake, covering 99% of the sequence with a redundancy of 5.5 peptides per residue (Fig. S5A). For AosR, we identified 129 peptides covering 100% of the sequence with a redundancy of 6.6 peptides per residue (Fig. S5B). We first examined the absolute deuterium uptake of ClpS and AosR to test whether regions that AF3 predicts to be ordered or disordered reflect the expected protection patterns (Fig. S6). Peptides spanning the N terminus of ClpS (residues 1-25) reached 40–70% relative deuterium uptake at the earliest D_2_O exposure time (10 s), as expected for an unstructured segment (Fig. S6). In contrast, most peptides in the structured C-terminal domain showed little uptake (0-20%) until the 1000-minute timepoint (Fig. S6A). These uptake patterns are consistent with the AF3 prediction of a disordered N terminus and a highly structured C-terminal domain in ClpS (Fig. S2A), and with the experimental structures of ClpS homologues (19, 20). In AosR, most peptides, including those spanning the disordered N terminus and the low-confidence α3–α4 region, showed substantial uptake from the earliest timepoint (Fig. S5B). The exceptions were segments spanning residues 29–55 (β1, β2, α1), 133–140 (α4), 155–175 (α5), and 200–213 (α6), which showed minimal uptake before the 10-min timepoint. These protected segments correspond to secondary structure elements that AF3 predicts with high confidence (Fig. S2B). Taken together, the absolute deuterium uptake profiles of ClpS and AosR agree closely with the structures predicted by AF3, providing experimental support for the predicted structures of both proteins.

### HDX-MS maps the ClpS–AosR binding interface onto the AF3-predicted interface

We next used two-state HDX-MS to map the ClpS–AosR binding interface. This approach compares the deuterium uptake of a protein in its free and bound states (35). Segments directly involved in binding typically show reduced uptake, whereas allosteric effects can manifest as either a decrease or an increase in uptake (35, 38). This analysis revealed that AosR binding induced widespread protection in the folded C-terminal domain of ClpS, with the largest decreases in uptake at later exposure timepoints (Fig. 4A). The largest reductions in deuterium uptake occur in peptides spanning residues 61–84, which correspond to α2, α3, and β2, and contain several residues predicted to contact AosR (Fig. 1E). Peptides spanning residues 31–47 were also protected, most notably at early timepoints (Fig. 4A). By contrast, peptides confined to the disordered N terminus of ClpS showed no change upon AosR binding, consistent with the AF3 prediction that this region does not participate in the interaction (Fig. 4A). In AosR, ClpS binding reduced deuterium uptake at early timepoints in three predominantly helical regions. These regions span residues 57–60 (α1), 80–97 (α3), and 119–140 (α4), which lie at or near the AF3-predicted ClpS-binding interface and contain several predicted contact residues (Fig. 1E, 4B). We also observed modest increases in deuterium uptake at later timepoints in peptides spanning residues 164–172 and 201–209, which lie further away from the predicted interface and may reflect binding-induced allosteric changes in AosR (Fig. 4B). In summary, our HDX-MS data localize the ClpS–AosR binding interface to the same structural elements predicted by AF3, providing experimental support for the predicted binding mode.

**Figure 4.**
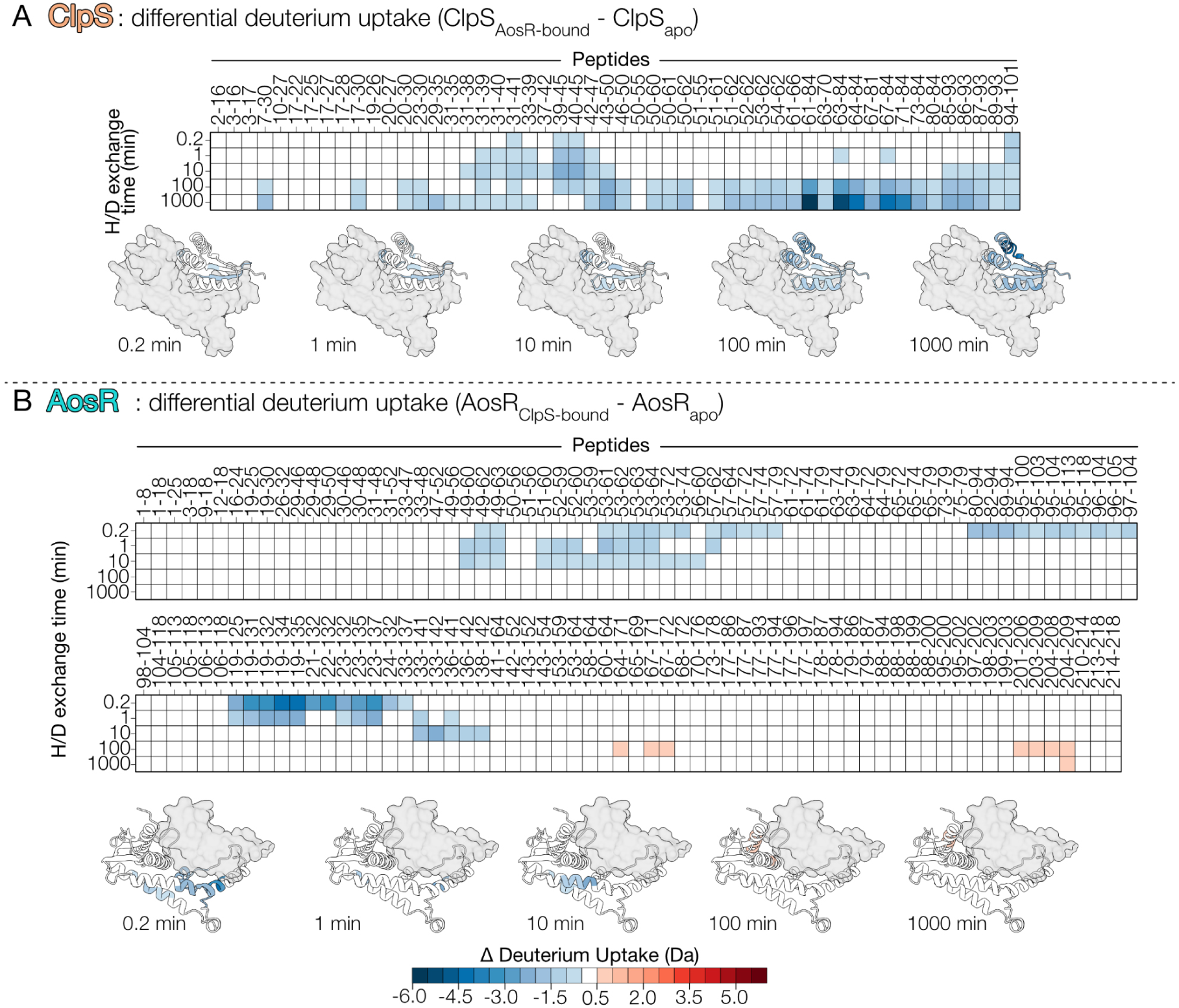
HDX-MS reveals the binding interface and conformational changes induced by ClpS-AosR complex formation. Heat maps from a continuous labelling bottom-up HDX-MS experiment show differential deuterium uptake in the bound state relative to the apo state of both ClpS (*A*) and AosR (*B*). Peptides, listed along the horizontal axes of each heat map, are coloured based on uptake differences of at least 0.5 Da, according to the colour bar (bottom), along increasing deuterium exposure times listed down the vertical axes. Uptake differences are additionally mapped directly onto the AlphaFold3-predicted complex structure. The protein of interest (ClpS in panel A, AosR in panel B) is shown as a cartoon, and the binding partner is shown as a grey surface to better distinguish the binding interface of each chain. The two chains are shown in separate panels to reduce clutter and to delineate the interface contributed by each protein.

### ClpS has structurally adapted to engage AosR within the actinomycetota

The preceding experiments establish that ClpS engages AosR through a surface distinct from its N-degron pocket, which raised the question of whether this capacity is a conserved feature of mycobacterial ClpS. AosR homologues are restricted to the actinomycetota, indicating that the ClpS–AosR relationship evolved within this phylum. To identify features of ClpS that might support this role, we compared *Mtb* ClpS with the prototypical *E. coli* homologue. Alongside regions of absolute conservation that define the common ClpS scaffold, the alignment revealed three insertion or deletion events (Fig. 5A). A deletion spanning *Mtb* residues 1–7 and an insertion between Pro20 and Val21 are compensatory and map to the divergent, disordered N termini. A second insertion adds six residues between Ala90 and Ala91, at the C-terminal end of helix α3. Superimposing the *E. coli* ClpS structure (PDB 3O1F) onto *Mtb* ClpS in our ClpS–AosR model showed that this insertion extends α3 by a full helical turn, which would clash severely with helix α5 of AosR (Fig. 5B). *E. coli* ClpS therefore could not engage AosR in the predicted binding mode, and yielded a low-confidence AF3 prediction with a distinct ClpS orientation (Fig. S7A). Across actinomycetota ClpS homologues, we found the same short-α3 architecture in every case (Fig. S8), and in each genome *clpS* lay immediately upstream of an *aosR* homologue, linking this structural feature to the presence of a candidate partner. Among non-actinomycetota ClpS proteins, only *Arabidopsis thaliana* ClpS1 shared the shorter α3. *A. thaliana* encodes no AosR homologue, and an AF3 model of its ClpS with *Mtb* AosR was of low confidence, consistent with α3 length being necessary but not sufficient for binding (Fig. 6B). Two further actinomycetota-specific surface features support the interaction. Tyr45, conserved as Tyr or Phe across actinomycetota but typically polar in other species, packs against hydrophobic residues of AosR, and residues 88–92 at the tip of α3 and the following loop are conserved and more hydrophobic than in other homologues. These residues form a surface that nestles against AosR in the model and that the acidic homologues residues in *E. coli* ClpS would not accommodate.

**Figure 5.**
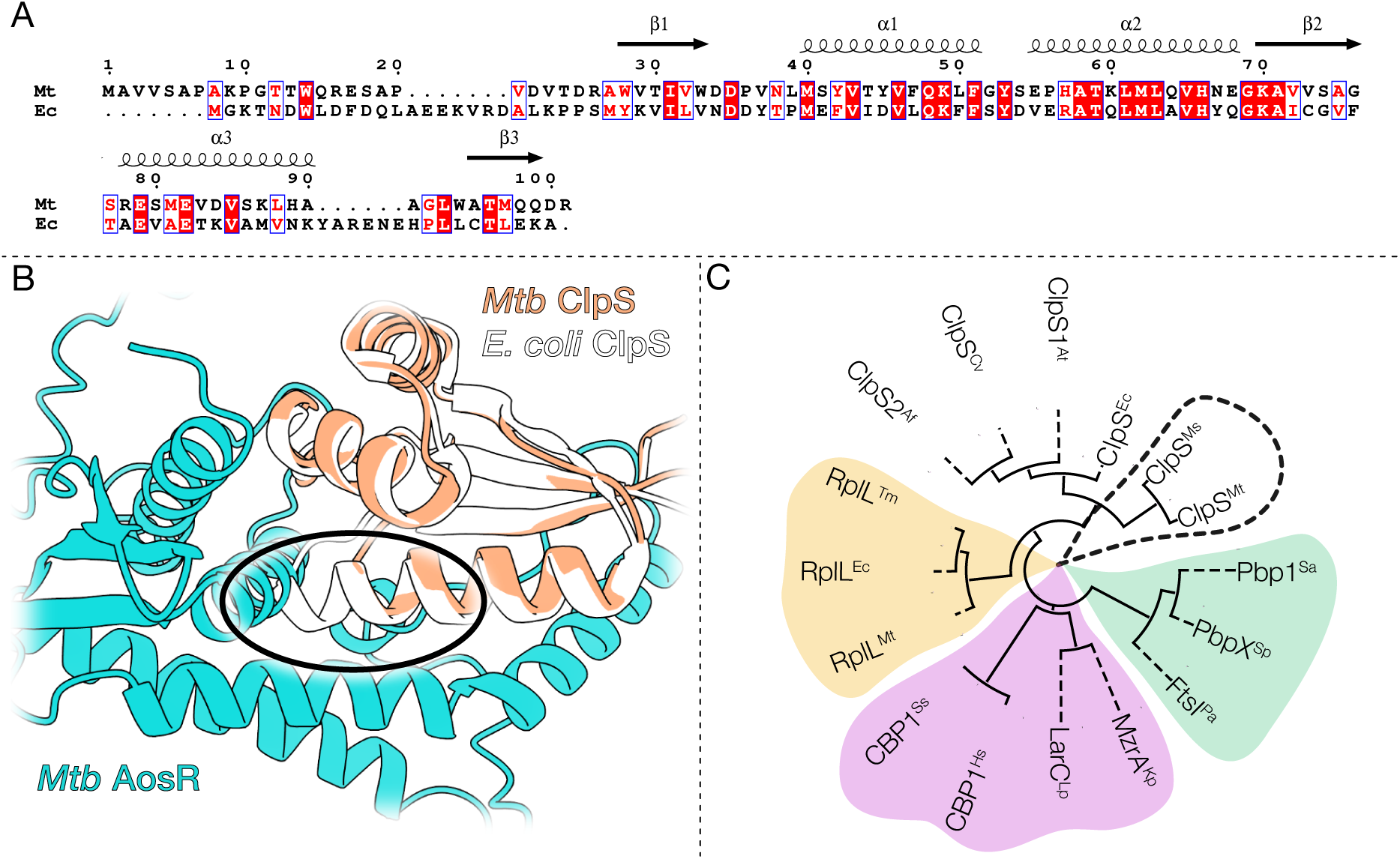
ClpS has structurally adapted to engage AosR within the actinomycetota. (A) Pairwise sequence alignment of *Mtb* and *E. coli* ClpS; square brackets mark insertion and deletion events, and insertion 2 extends α3 in *E. coli* ClpS (green helix). (B) Superposition of *E. coli* ClpS (white; PDB 3O1F) onto *Mtb* ClpS in the ClpS–AosR model (coloured as in Fig. 1E) shows that the six-residue α3 insertion in *E. coli* ClpS would clash with AosR α5. (C) Unrooted, structure-guided phylogeny of ClpS and ClpS-like proteins; clades partition by function, and the actinomycetota ClpS adaptors form a distinct sub-clade (dashed outline).

Given that ClpS appears to have acquired a regulatory partner within the actinomycetota, we asked whether structural diversification of ClpS is more broadly associated with changes in function. A structural-homology search of the Protein Data Bank using the AF3 model of *Mtb* ClpS using DALI returned predominantly ClpS adaptors, but also ClpS-like domains with unrelated roles, including the ribosomal protein RplL and cell-wall enzymes (Table S7). A structure-guided phylogeny built from these homologues partitioned them cleanly by function despite comparable backbone RMSD values, indicating that subtle structural differences, rather than gross changes in fold, distinguish these activities (Fig. 5C). Within this phylogeny, the *Mtb* and *Mycolicibacterium smegmatis* adaptors formed a distinct ClpS sub-clade, consistent with a specialized, actinomycetota-specific role. More broadly, proteome-wide AlphaFold3 modelling in the related pathogen *Mycobacterium leprae* has shown that proteins encoded within the same operon are more than 300-fold more likely to interact than randomly chosen pairs (39), reinforcing our inference that the overlapping *clpS*–*aosR* locus encodes a genuine physical interaction and illustrating how structure-based prediction can identify such pathogen protein–protein interactions at scale.

## Discussion

Our data identify AosR as a direct binding partner of the mycobacterial Clp adaptor ClpS. This is an unexpected complex as ClpS is a proteolytic adaptor, whereas AosR is a transcription factor, and the two have no obvious reason to associate. To the best of our knowledge, no prior report has described a physical or functional link between ClpS and AosR. Because the conclusions from our work are drawn from in vitro biochemical experiments, we are unable to ascertain the biological significance of this interaction within *M. tuberculosis*, and the models we develop below are hypotheses meant to guide experiments in the bacterium. AosR is at the centre of the mycobacterial response to oxidative stress. Oxidation drives the formation of an intra-subunit disulfide bond in AosR, which then recruits the sigma factor SigH to switch on the CysM-dependent cysteine biosynthesis pathway and detoxify host-derived oxidative and nitrosative radicals (25). A ClpS–AosR interaction could feed into this pathway in several ways. Our HDX-MS data place the interface on AosR helices that lie away from its N-terminal redox-sensing motif, so ClpS is unlikely to block disulfide formation directly. It could instead affect the concentration of AosR available to the cell by recruiting it to ClpC1P1P2 for proteolysis, modulate its oligomeric state, or alter its engagement with SigH, any of which would alter how strongly the cysteine-biosynthesis pathway is induced. Whether ClpS tunes AosR levels, sequesters it, or delivers it to ClpC1P1P2 for degradation cannot be determined from binding data alone. How AosR engages ClpS is itself revealing. ClpS captures N-degron substrates in a dedicated hydrophobic pocket and delivers them to ClpC1P1P2. ClpS binds AosR differently; the predicted interface skirts the rim of the N-degron pocket without occluding it and spreads across a broad, largely electrostatic surface that ClpS does not use for N-degron recognition. Our HDX-MS data localize the protected regions to this same surface. AosR therefore appears to behave as a protein partner rather than a classical N-end rule substrate, raising the possibility that mycobacterial ClpS has a role beyond substrate delivery. Such a dual role would be an example of protein moonlighting, in which a single polypeptide performs a second, mechanistically unrelated function (40).

Several questions must be resolved in vivo to test these hypotheses. It remains unknown whether ClpS and AosR associate within *M. tuberculosis*, whether their interaction is modulated by oxidative stress within the pathogen, and whether it influences AosR activity, cysteine biosynthesis, or survival in the host. Several further questions follow from the genomic context of this interaction. Because the *clpS* and *aosR* reading frames overlap, the N-terminal region of AosR that carries the redox-sensing cysteines is encoded within this shared sequence, raising the possibility that the sensor arose through a de novo read-through event. Our comparative analysis shows that the shortened α3 helix of ClpS and the position of *clpS* immediately upstream of *aosR* are conserved across the actinomycetota (Fig. 5 and Fig. S8), indicating that the capacity for this interaction is not restricted to pathogenic mycobacteria, although whether it is functionally important across the phylum is not yet known. It also remains to be established how oxidation of the AosR cysteines is relayed to transcription, whether AosR engages DNA directly, and whether ClpS, AosR, and ClpC1 assemble into a ternary complex or instead form mutually exclusive pairs.

Because ClpS and AosR are each individually dispensable and are not established drug targets, understanding their interaction is more likely to advance our knowledge of the pathogen’s physiology than to lead directly to a new therapy. More broadly, our study shows how a single genomic clue, the overlap of *clpS* and *aosR*, can be converted by structure prediction into a concrete structural hypothesis, and how structural mass spectrometry can rapidly test that hypothesis at the level of stoichiometry, affinity, and interface. As structure prediction becomes routine, we expect this pairing to be a general and efficient way to identify, and subsequently probe, the protein-protein interactions that shape microbial physiology. Our study highlights the strength of coupling artificial intelligence tools with experimental structural biology to establish new connections between cellular pathways that were previously thought to be unrelated.

## Experimental Procedures

### Bioinformatic analysis

We used AlphaFold3 (AF3) to predict the structures of ClpS and AosR individually and in complex (26). *M. tuberculosis* ClpS (UniProt: P9WPC1) and AosR (UniProt: P9WM25) sequences were uploaded to AlphaFold Server (https://alphafoldserver.com). Monomeric ClpS and AosR, as well as the ClpS:AosR complex at 1:1, 2:1, 1:2, and 2:2 stoichiometries, were each predicted with five unique seeds (seeds 1 through 5), yielding five ranked models per seed. Models were assessed using the AF3 confidence metrics pLDDT, PAE, pTM, and ipTM, and seed-to-seed reproducibility was evaluated from the backbone RMSD of the folded domains.

We characterized the predicted ClpS–AosR interface *in silico* using all five AF3 models of the complex (randomized seed). We used the MAPIYA Contact Map Server to identify interchain residue interactions with predicted involvement in ClpS–AosR binding. The distance cut-off was set to 4 Å (29). Finally, we used the Protein Interfaces, Surfaces, and Assemblies (PISA) server to calculate the interface area, the number of interchain hydrogen bonds, and the free energy change upon complex formation (ΔG^i^) (28).

Sequence homologues of *Mtb* ClpS (UniProt P9WPC1) and AosR (UniProt: P9WM25) were identified by BLAST against UniProtKB. Multiple sequence alignments were generated with Clustal Omega using default settings (41) and rendered with ESPript 3 (42). Structural homologues were identified by querying the Protein Data Bank with the AlphaFold model of *Mtb* ClpS (AF-P9WPC1-F1) using DALI (43). A structure-guided phylogenetic tree was constructed from a subset of the resulting structures with Foldtree using default settings (44).

### Gene expression and protein purification

Full-length *M. tuberculosis* AosR, as well as ClpS^ΔN^ and AosR^ΔN^, each with an N-terminal His_6_-SUMO tag, were cloned into pET28a+ expression vectors at the NcoI and XhoI restriction sites by Twist Bioscience. Full-length *Mtb* ClpS was similarly cloned, but using a pET24+ expression vector. All genes were codon-optimized for expression in *E. coli*.

Plasmids were transformed into T7 Express *lysY* competent *E. coli* cells (New England Biolabs) by heat shock. Cells were grown at 37 °C in 1 L of lysogeny broth (LB, 10 g/L tryptone, 5 g/L yeast extract, 10 g/L NaCl) supplemented with 30 µg/mL kanamycin until an OD_600_ value of ∼0.6 was reached. Isopropyl β-D-1-thiogalactopyranoside (IPTG) was then added to 200 µM to induce protein production, which was carried out for approximately 18 hours at 18 °C. Cells were harvested by centrifugation at 5,000 × *g* for 30 minutes at 4 °C. Pellets were collected and stored at −20 °C until purification.

Cell pellets were thawed at room temperature and resuspended in lysis buffer (50 mM Tris, 500 mM KCl, 10% glycerol, pH 7.5). Cells were then lysed by sonication (Heat Systems INC Sonicator ® XL 2020 Ultrasonic Liquid Processor). The lysate was clarified by centrifugation at 30,000 × *g* for 30 minutes at 4 °C. The supernatant was passed over an immobilized metal affinity chromatography (IMAC) column packed with Ni^2+^-charged chelating Sepharose (Cytiva), that had been equilibrated with lysis buffer. The flowthrough was collected and passed over the column one additional time, before the column was washed with 50 mL lysis buffer. A second wash was applied using 50 mL lysis buffer supplemented with 50 mM imidazole. The column was next washed with a final 50 mL lysis buffer. Bound protein was eluted with 50 mL elution buffer (lysis buffer supplemented with 500 mM imidazole). The eluate was incubated overnight at 4 °C with ubiquitin-like-specific protease 1 (Ulp1) while being dialyzed (MWCO 3.5 kDa) against dialysis buffer (lysis buffer supplemented with 1 mM dithiothreitol, DTT) to cleave the His_6_-SUMO tag. Following dialysis, the sample again passed over a charged IMAC column to isolate the freed protein, collected in the flowthrough, from the purification tag. The tag-free protein from the reverse-IMAC step containing the protein of interest was next concentrated using Amicon Ultra-15 centrifugal filters (Millipore; 3,000 Da MWCO for ClpS and ClpS^ΔN^, and 10,000 Da MWCO for AosR and AosR^ΔN^) and further purified by size-exclusion chromatography (SEC). SEC was performed at 4 °C with SEC buffer (20 mM HEPES, 150 mM KCl, 5 mM DTT, pH 7.5) using a fast protein liquid chromatography (FPLC) instrument (AKTA Pure™ ; Cytiva) equipped with a Superdex™ 75 Increase 10/300 GL column (Cytiva). The SEC elution fractions were assessed for purity using SDS-PAGE with Coomassie brilliant blue staining for visualization. Fractions containing pure protein were pooled and concentrated. Final stock concentrations were quantified using a NanoDrop 2000 spectrophotometer (Thermo Fisher Scientific) using extinction coefficients and molecular weight values, as calculated by Expasy ProtParam (https://web.expasy.org/protparam/) (45). Protein stocks were stored at 4 °C for immediate use or flash-frozen in liquid nitrogen and stored at -80 °C for later use.

### Native MS

All native MS measurements were collected using a Waters SYNAPT™ G2Si in positive-ion mode, equipped with a nano-ESI source. Spectra were recorded across the 400-8000 m/z range with the time-of-flight mass analyzer in resolution mode, with a scan rate of 1 s^-1^. The quadrupole transmission profile was in automatic mode, and activation voltages were adjusted throughout the experiment to maximize the retention of higher-order protein structure (46). Additional instrument parameters are included in Table S4. Protein samples were introduced into the ion inlet using borosilicate capillaries pulled to a fine tip using a P-1000 micropipette puller (Sutter Instrument). Capillaries were loaded with 10 µL of protein sample. Voltage was applied using a platinum wire threaded into the open end of the capillary. The raw spectra were deconvoluted using UniDec (31).

100 mM ammonium acetate was prepared using LC/MS grade ammonium acetate (cat. # A114-50, Fisher) and LC/MS grade water (cat. # W74, Fisher). pH was adjusted to 7.5 using LC/MS grade ammonium hydroxide (cat. # 6000311, Fisher). ClpS^ΔN^ and AosR^ΔN^ underwent three cycles of buffer exchange into the above 100 mM ammonium acetate solution using the Amicon ® Ultra Centrifugal Filters. We analyzed ClpS^ΔN^ and AosR^ΔN^ individually (10 µM) and as an equimolar mixture (10 µM of each protein), following a ∼30-minute incubation at room temperature.

### Isothermal titration calorimetry

Titrations were performed on a Waters TA Instruments Affinity ITC LV with a 185 µL sample cell at 25 °C in SEC buffer with AosR^ΔN^ in the cell and ClpS^ΔN^ in the syringe. Three titrations of 100 µM ClpS^ΔN^ into 10 µM AosR^ΔN^ were performed, each comprising 20 injections of 2.0 µL, spaced 300 seconds apart. Injection heats were integrated from the raw thermograms in NanoAnalyze (TA Instruments).

Binding was modelled assuming a single interaction site. *K*_d_ and ΔH were fitted globally across the three titrations, and the stoichiometry *n* was fitted independently for each replicate. The dilution heat of each titration was taken as the mean heat of its last six injections and these data points were not fitted; no injections aside from this were excluded. A model-free estimate of per-injection noise (0.32–0.43 µJ) was obtained for each replicate from the scatter of the last eight injections about a linear trend and was used for weighting their data points in the global fit. The fit carried five free parameters against 60 injections and returned a reduced χ^2^ of 1.44. 95% confidence intervals for *K*_d_ and ΔH were obtained by profile likelihood (Δ χ^2^ = 3.84 × reduced χ^2^). The reported *n* and its 95% confidence interval are the mean of the values obtained from the single-titration fits. Fitting was performed with an in-house Python script.

### Hydrogen-deuterium exchange mass spectrometry

We performed continuous labelling, bottom-up hydrogen-deuterium exchange mass spectrometry experiments on both isolated ClpS and AosR, and with a mixture of ClpS and AosR (Table S5). We prepared three master mixes in equilibration buffer (20 mM HEPES, 150 mM KCl, 5 mM DTT, pH 7.5): 50 µM ClpS or 50 µM AosR, and an equimolar mixture of both proteins at 50 µM each. After a 30-min equilibration, we initiated HDX by diluting each master mix five-fold into exchange buffer (D_2_O-based, 20 mM HEPES, 150 mM KCl, pD 7.5). The pD was corrected for the glass electrode isotope effect (pD = pH_read_ + 0.4) (47, 48). Exchange reactions were carried out in triplicate at room temperature.

Following onset of deuterium exposure, 50 µL aliquots were collected at defined timepoints (10 s and 1, 10, 100, and 1000 min). At each time point, the reaction was quenched by the addition of 100 µL quench buffer (3 M guanidinium chloride, 250 mM Na_2_H_2_PO_4_, 3 mM n-dodecylphosphocholine, pH 1.89) and 50 µL equilibration buffer to a 50 µL sample of the exchange reaction. This lowered the pH to 2.5, slowing exchange to a negligible rate, after which the mixture was flash-frozen in liquid nitrogen. Undeuterated control samples were prepared identically, with equilibration buffer in place of exchange buffer. All samples were stored at -80 °C until analysis.

All HDX-MS experiments were recorded on a Synapt G2Si instrument coupled to a Waters ACQUITY™ M-Class UPLC™ equipped with HDX technology. 125 pmol of quenched samples (250 pmol for the complex; 125 pmol of each protein) were injected onto the LC/MS system, where they were first passed through a protease column containing immobilized nepenthesin-2 (AffiPro, AP-PC-004, 1 mm × 20 mm) for online proteolytic digestion at 15 °C. Generated peptides were trapped for 3 minutes at 0 °C using a BEH™ C18 column (1.7 µm, 2.1 mm × 5 mm; part # 186003975, Waters). Peptides were then separated by reverse-phase liquid chromatography on an HSS T3 column (1.8 µm, 1.0 mm × 50 mm; part # 186003535, Waters) using an 8-minute acetonitrile: H_2_O gradient (5-35% acetonitrile) acidified by 0.1% formic acid. Both trapping and peptide separation were performed at a flow rate of 100 µL/min. The syringe and sample loop were cleaned between each sample with a solution of 1.5 M guanidinium hydrochloride, 4% (v/v) acetonitrile, 0.8% (v/v) formic acid, and 6 mM n-dodecylphosphocholine.

The LC outflow was directed to a Waters SYNAPT™ G2Si quadrupole ion mobility time-of-flight (Q-TOF) mass spectrometer with a low-flow electrospray ionization (ESI) source. The instrument was operated in positive ion mode, with capillary voltage set to +3 kV, the TOF mass analyzer in resolution mode and ion mobility enabled. Spectra were recorded over the 50-2000 m/z range with a scan time of 0.4 s. The instrument was calibrated externally using sodium iodide over the 50-2000 m/z range, as well as dynamically calibrated using leucine enkephalin (1+ ion, *m/z* 556.2771) infused through the LockSpray capillary at a flow rate of 10 µL/min, sampled every 20 seconds.

All experiments were recorded in technical triplicate for all deuterated and undeuterated samples. Three undeuterated samples containing both ClpS and AosR were used for peptide mapping using a drift time-aligned MS^E^-type experiment described previously (49). Using Waters ProteinLynx Global Server (v3.0.3), these data were searched against the sequences of both ClpS and AosR to generate a list of peptides for each protein. Peptides were filtered according to Sørensen and Salbo (50). Data from the deuterated samples were imported into DynamX v3.0 (Waters) for analysis. Each peptide was manually inspected across all samples for quality and high signal-to-noise ratio. Significant differences in deuterium uptake were identified using a global |ΔHX| threshold calculated as described by Hageman and Weis (2019) (51). A pooled standard deviation (s_p_ = 0.11 Da) was obtained from 1,810 replicate standard deviations across all peptides, states and exposures, propagated to the standard error of the difference between the free and bound states (*n* = 3 technical replicates each), and multiplied by the two-tailed Student’s t value at a 99% confidence level (α = 0.01, df = 4), yielding a minimum threshold of 0.41 Da. Here we used a more conservative threshold of 0.5 Da for all comparisons. Heat maps were generated using HDgraphiX (52).

## Data Availability

All raw data for native MS and HDX experiments are available from the MassIVE database at entry MSV000104182. Additional details regarding HDX experiments are given in Table S5.

## Acknowledgements

JNCH acknowledges support from a Natural Sciences and Engineering Research Council of Canada Undergraduate Student Research Award, and a University of Guelph College of Biological Science Graduate Tuition Scholarship. AH acknowledges a International Doctoral Tuition Scholarship from the University of Guelph Office of Graduate and Postdoctoral Studies, and an Ontario Graduate Scholarship. SQWC acknowledges support from a Natural Sciences and Engineering Research Council of Canada Graduate Research Scholarship – Doctoral. TJBF was awarded a postdoctoral fellowship from the Canadian Institutes of Health Research (FPE-194084). Funding for this work was provided by Natural Sciences and Engineering Research Council of Canada to SV (RGPIN-2021-02843) and RWH (RGPIN-2025-03947). We thank Prof. Matthew Kimber (University of Guelph) for critical reading of the manuscript.

