## Supporting Information for "*M. tuberculosis* ClpS adaptor binds the oxidative-stress regulator AosR: insights from native and hydrogen-deuterium exchange mass spectrometry"

**Running title:**
ClpS binds the oxidative-stress regulator AosR in *Mtb*


**Authors:**
Jenna N. C. Harris[1], Aizaz Humayun[1], S. Quinn W. Currie[1], Taylor J. B. Forrester[1,2], Robert W. Harkness[1], and Siavash Vahidi[1]

**Affiliations:**
[1]Department of Molecular and Cellular Biology, University of Guelph, Guelph, Ontario, Canada, N1G 2W1
[2]Department of Anatomy and Cell Biology, McGill University, Montréal, Québec, Canada

**Correspondence to:**
Siavash Vahidi; E-mail: svahidi@uoguelph.ca


**This file contains the following materials:**
Supplemental Figures 1-8
Supplemental Tables 1-8

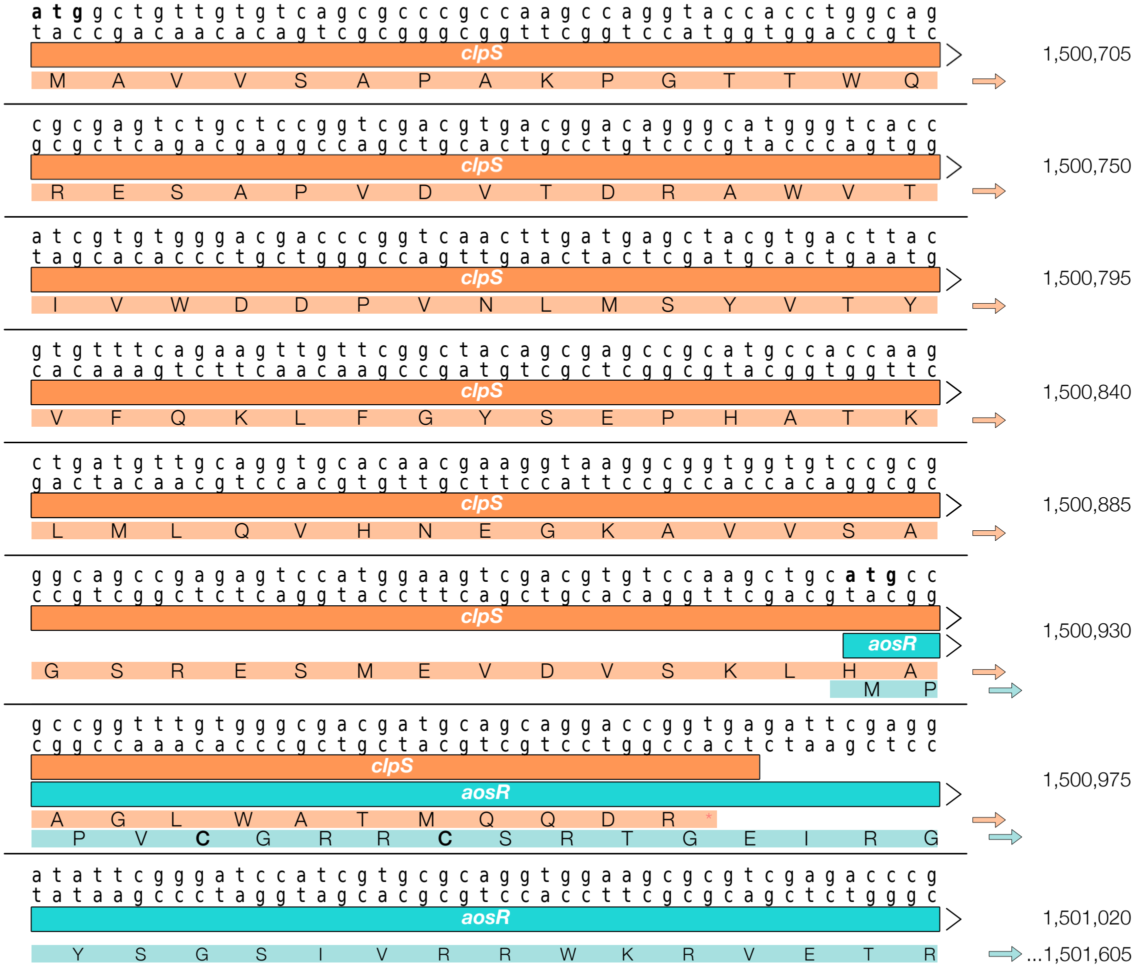


**Supplemental Figure 1.** Sequence overlap between *clpS* and *aosR*. Start codons are bolded for each protein, as are the two redox-sensing cysteine residues in the translated AosR amino acid sequence.

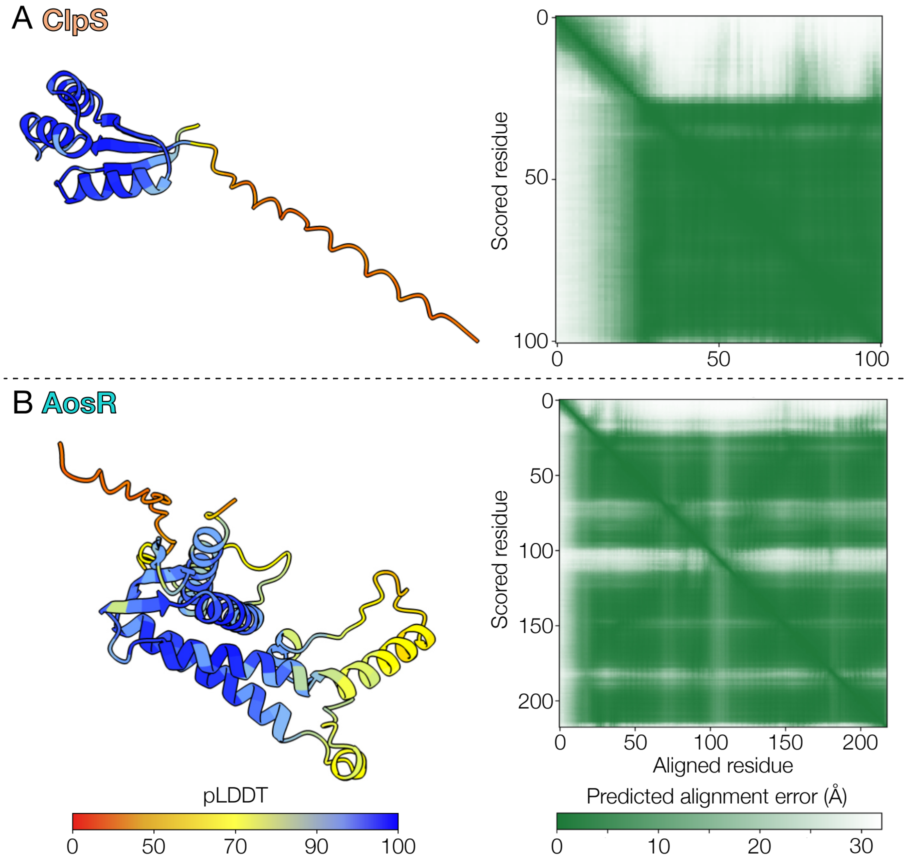


**Supplemental Figure 2.** Monomeric structures of apo-ClpS (*A*) and apo-AosR (*B*) as predicted by AlphaFold3. Confidence of these predictions is indicated by pLDDT (mapped onto predicted structure according to colour bar) and PAE (plotted to the right).

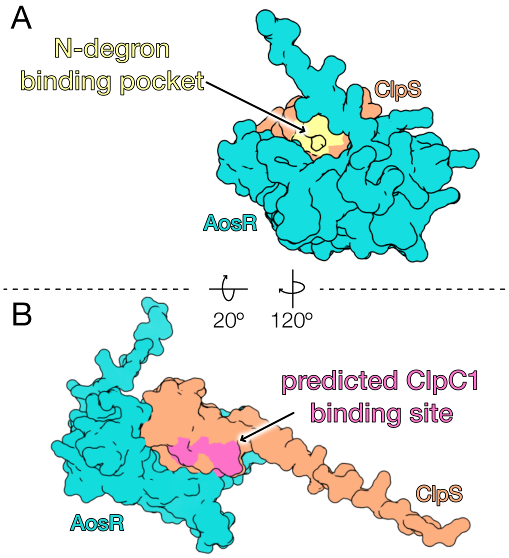


**Supplemental Figure 3. Predicted N-degron and ClpC1 N-terminal domain (NTD) binding sites of ClpS, shown in complex with AosR.** The residues involved in both N-degron (yellow) (*A*) and ClpC1 NTD (purple) (*B*) binding are described by Presloid et al, where they were determined by sequence conservation analysis relative to the *E. coli* homolog (16).

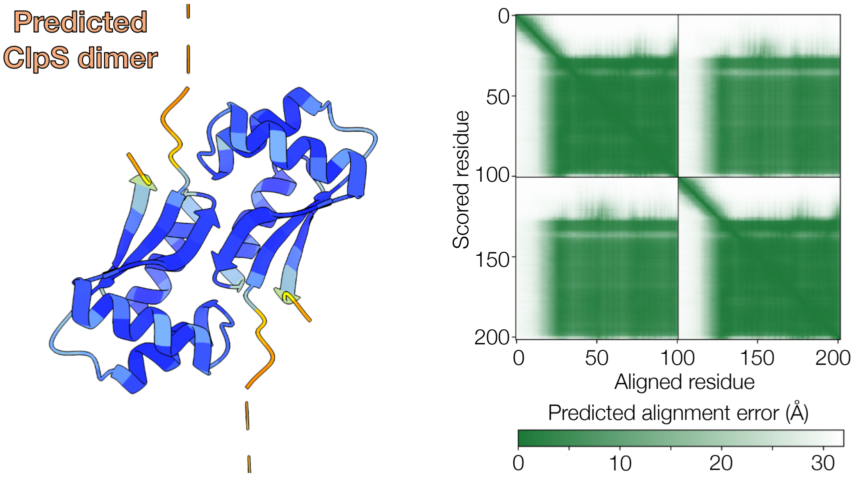



**Supplemental Figure 4.** AF3-predicted structure of the *Mtb* ClpS homodimer. pLDDT is mapped onto predicted structure according to colour bar and PAE is plotted to the right.

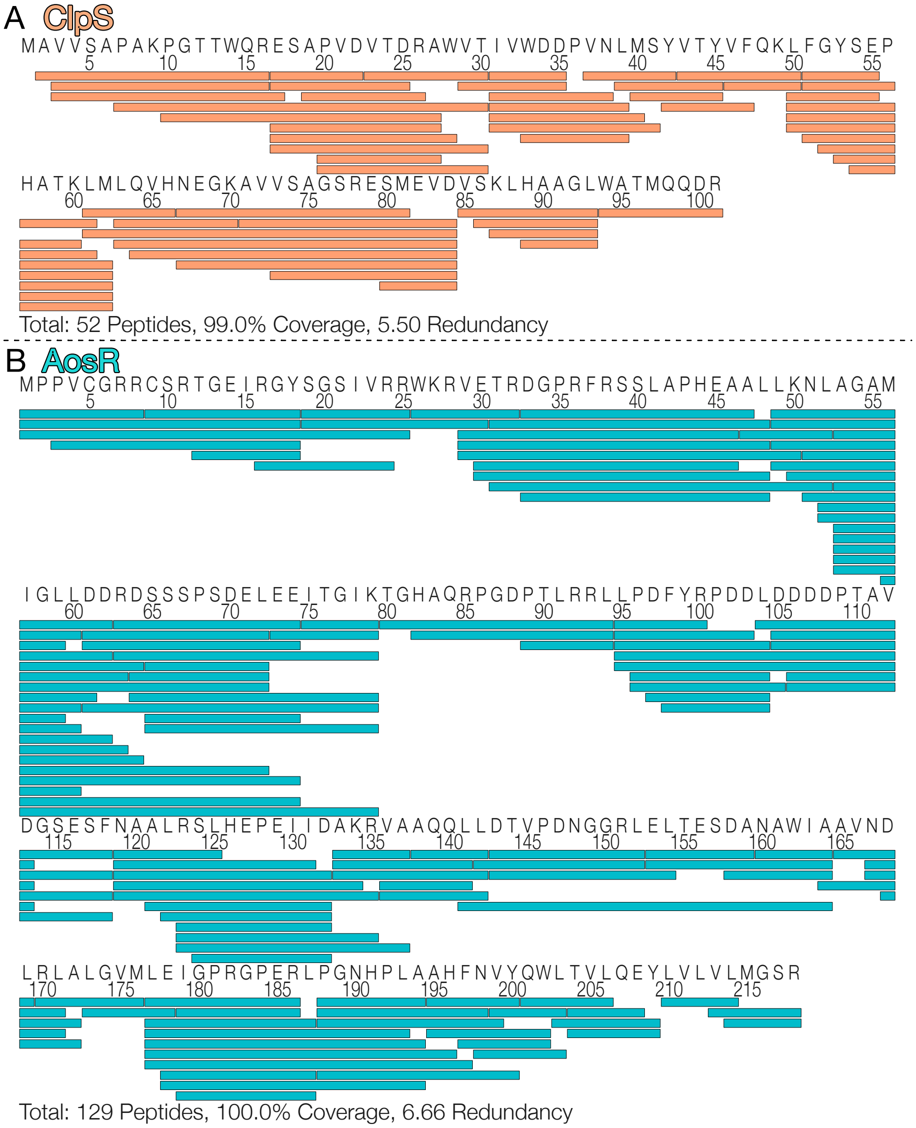


**Supplemental Figure 5.** Sequence coverage maps for NepII-generated peptides for ClpS (*A*) and AosR (*B*) analyzed in HDX-MS experiments.

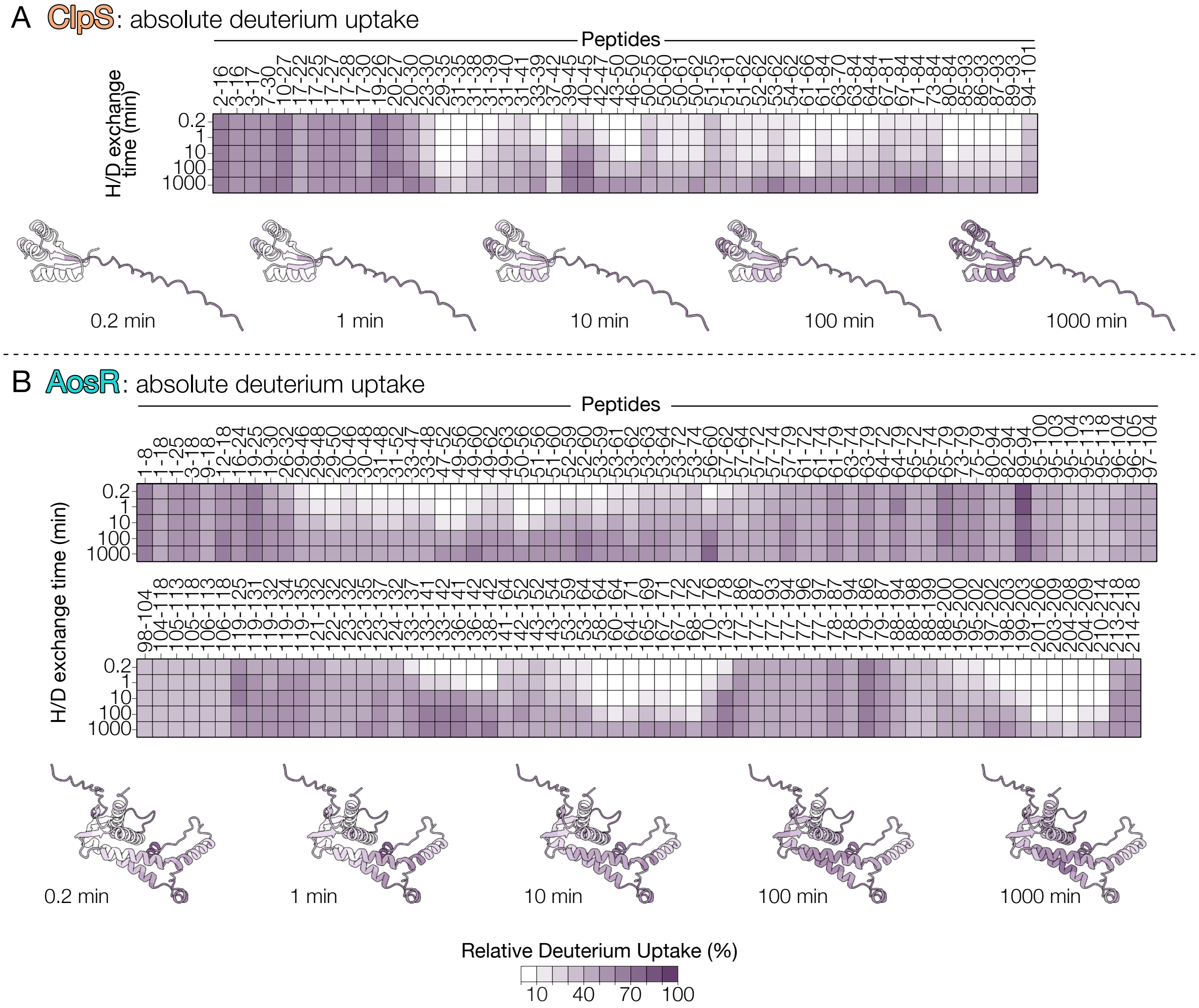


**Supplemental Figure 6. Absolute deuterium uptake in apo-ClpS (*A*) and AosR (*B*).** Heat maps demonstrate the achieved percentage of possible deuterium uptake in each peptide (the observed uptake divided by the number of exchangeable backbone amides) over the deuteration period according to the colour bar (bottom). Peptides are listed along the horizontal axis and time points are listed along the vertical axis. Uptake patterns are additionally mapped onto the AF3-predicted monomeric structures of both ClpS (*A*) and AosR (*B*) to better visualize localization of these changes.

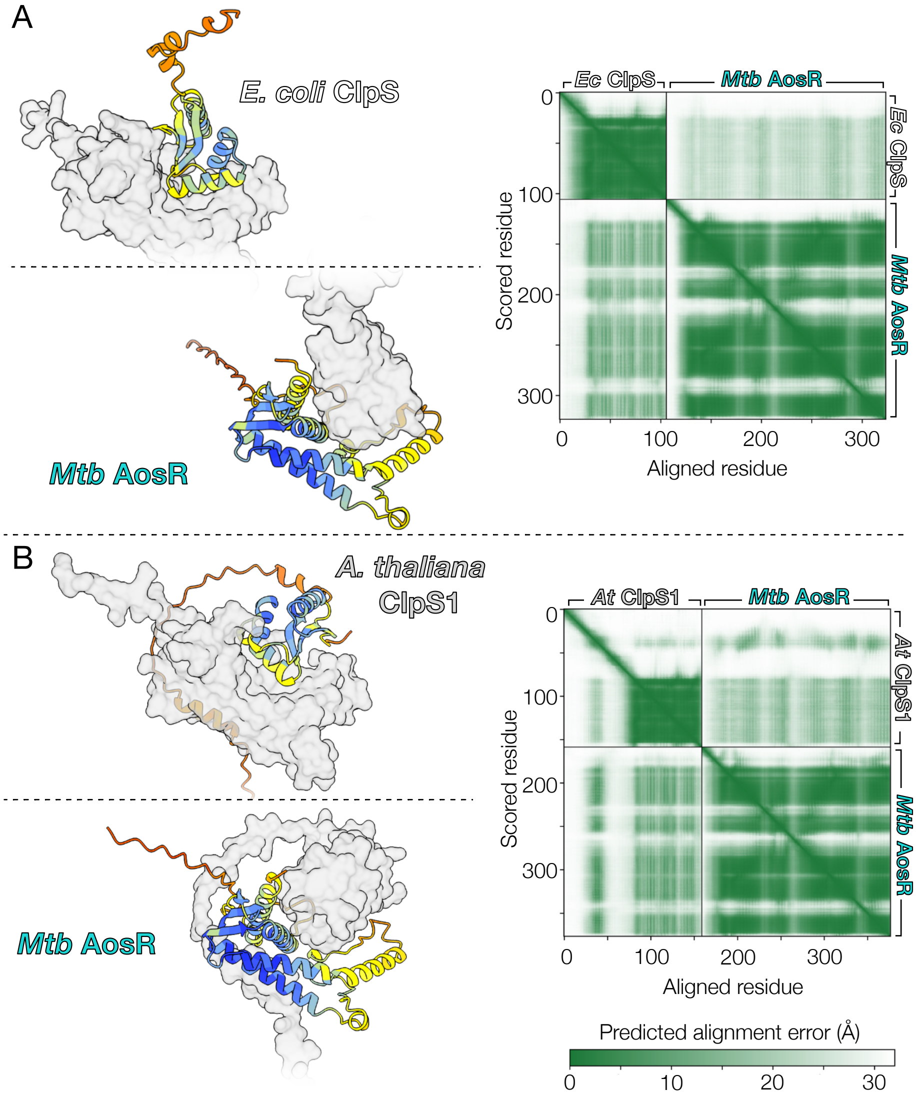


**Supplemental Figure 7. AF3 predictions of *Mtb* AosR in complex with (*A*) *E. coli* ClpS and (*B*) *A. thaliana* ClpS1.** Confidence of these predictions is indicated by pLDDT (mapped onto predicted structure according to colour bar) and PAE (plotted to the right).

```
                                            1                    10                           20        30
Mtb_P9WPC1      ............................MAVV.........SAP....AKPGTT.......WQ............RESAPVDVTDRAWVT
Ma_B1MLY4       ..........................................MGAPARALPGTT.......AE............RSVEHVDETQSPWVT
Ms_A0R1X7       ..........................................MVTPAKARPGTR.......EE............VDVASVESTEAPWVT
Tp_D5UWP5       ..................................M...TDSSAAAP..GSPGVS.......GQPG......SAATLERETDRAIDKPWVT
Cd_Q6NFN0       .........................MY..GATNDV...NALGV.....VLSSSM.......ATPS......LDEEMAVEVASSENLPWMC
Gb_D0L9M6       ............................MSPD..V...TRAHEATP..GGPGSG.......GAAV......ADP.EVADGATDLDRPWMT
Mav_A0QCZ8      ............................MVVM.........SAPTEPKSRPGTT.......GQ............RESAPEDVTASPWVT
Mk_A0ACS1EG08   ............................MVAA.........SAP....AKPGST.......GQ............RESAPVDVTASPWVT
Ml_P53423       .........................MWVMVVT.........LAPIEPKVRPNTT.......WQ............HESAPVDITAARWVT
Mt_A0ACD2EJZ8   .............................MAT.........SAATSTPVKPQGT.......GQ............RQADPVEDTASPWVT
Mu_A0ABY3V932   ............................MVVA.........SAP....AKPGSV.......EQ............QESASRDATASPWVT
Mc_A0A0E3XMZ9   ..........................................MGAPARALPGTT.......AE............RSVEHVDETQSPWVT
Na_U5E2X5       ............................MAVCNPV...RPGAVTDAV.NAALSA.......AQAT......PEAVEQTEILEAEDRPWVT
Re_A0A3S5Y5J2   ............................MAPCSTM...TTFPTTLPVGKMPAAA.......PQVS......PAEAEIEETVEAQDRPWVT
Sc_Q9S2G5       .....................................................M.......EIEK......TESAEEVFAVPEPDVPWVT
At_Q9SX29       METAICGRLALAPSSLFNSKSGDKHLVSKGPCVNRSILMTLSTSAALGKGGGVLDKPIIEKTTPG......RESEFDLRKSKKIAPPYRV
Ec_P0A8Q6       .........................................................MGKT...NDWLDFDQLAEEKVRDALKPPSMYKV
Kp_A6T6X9       ..........................................................MSK...RDWLDFEHLVDDEVRDAIKPPSMYKV
St_P67649       .........................................................MGKT...NDWLDFDQLVEDSVRDALKPPSMYKV
Af_Q8UD95       ................................................................MSDSPVDLKPKPKVKPKLERPKLYKV
Cv_Q9A5I0       .............................MIC.............PPGEN.....KSMAERKQGGQGNGVGSSVVTEVKPKTQKPSLYRV

                        40         50        60        70        80              90       100
Mtb_P9WPC1      IVWDDPVNLMSYVTYVFQK.LFGYSEPHATKLMLQVHNEGKAVVSAGSRESMEVDVSK......LHAAGLWATMQQDR...
Ma_B1MLY4       IVWDDPVNLMNYVAYVFQQ.LFGYSETEATNLMLQVHHEGKAVVSCGARESMEIDVSK......LHAAGLWATLQQDR...
Ms_A0R1X7       IVWDDPVNLMSYVTYVFQK.LFGYSEPHATKLMLQVHNEGKAVVSAGSRESMEVDVSK......LHAAGLWATMQQDR...
Tp_D5UWP5       VVWDDPVNLMSYVTFVFRK.VFGYSTSKAKELMMQVHTEGKAVVSTGDRDKVEGDVRK......LHAAGLWATMQRDS...
Cd_Q6NFN0       IVWDDPVNLMSYVTYVFQT.ILGYSKKRATELMMQVHTEGKAVVSSGERDKVEADVKK......LHTAGLWATMQQGG...
Gb_D0L9M6       IVWDDPVNLMRYVTFVFQK.IFGYSESKANQLMMQVHTEGKAVVSSGDRDKVETDVRK......LHAAGLWATMQRDT...
Mav_A0QCZ8      IVWDDPVNLMTYVTYVFQK.LFGYSEPHATKLMLQVHNEGKAVVSAGSREAMEVDVSK......LHAAGLWATMQQDR...
Mk_A0ACS1EG08   VVWDDPVNLMSYVTYVFQK.LFGYSEPHATKLMLQVHNEGKAVVSAGSREAMEVDVSK......LHAAGLWATMQQDR...
Ml_P53423       IVWDDPVNLMAYVTYVFQK.LFGYSEPHATKLMLQVHNEGKAVVSMGSRESMEVDVSK......LHAAGLWATMQQDR...
Mt_A0ACD2EJZ8   IVWDDPVNLMTYVTYVFQK.LFGYSEPHATKLMLQVHHEGKAVVSAGSRESMEVDVSK......LHAAGLWATMQQDR...
Mu_A0ABY3V932   IVWDDPVNLMTYVTYVFQK.LFGYSEPHATKLMLQVHNEGRAVVSAGSREAMEVDVSK......LHAAGLWATMQQDR...
Mc_A0A0E3XMZ9   IVWDDPVNLMNYVAYVFQQ.LFGYSESEATNLMLQVHHEGKAVVSCGARESMEIDVSK......LHAAGLWATLQQDR...
Na_U5E2X5       VVWDDPVNLMHYVTYIFQK.LFGYSKAKATELMLQVHNEGKAVVSSGSRDKMEQDVRR......LHAAGLWATMQRDD...
Re_A0A3S5Y5J2   VVWDDPVNLMHYVTYIFQK.LFGYSKAKATDLMMQVHKEGKAVVSSGSRDKVENDVRK......LHAAGLWATMQRDDS..
Sc_Q9S2G5       IVHNDPVNLMSYVTYVFQS.YFGYSKDKATKLMMDVHHKGRAVVSSGSREEMERDVQA......MHGYGLWATLQQDRK..
At_Q9SX29       ILHNDNFNKREYVVQVLMKVIPGMTVDNAVNIMQEAHINGLAVVIVCAQADAEQHCMQ......LRGNGLLSSVEPDGGGC
Ec_P0A8Q6       ILVNDDYTPMEFVIDVLQK.FFSYDVERATQLMLAVHYQGKAICGVFTAEVAETKVAMVNKYARENEHPLLCTLEKA....
Kp_A6T6X9       ILVNDDYTPMEFVIDVLQK.FFSYDVERATQLMLTVHYEGKAICGVFTAEVAETKVAMVNQYARENEHPLLCTLEKA....
St_P67649       ILVNDDYTPMEFVIDVLQK.FFSYDVERATQLMLAVHYQGKAICGVFTAEVAETKVAMVNKYARENEHPLLCTLEKA....
Af_Q8UD95       MLLNDDYTPREFVTVVLKA.VFRMSEDTGRRVMMTAHRFGSAVVVVCERDIAETKAKEATDLGKEAGFPLMFTTEPEE...
Cv_Q9A5I0       LILNDDYTPMEFVVYVLER.FFNKSREDATRIMLHVHQNGVGVCGVYTYEVAETKVAQVIDSARRHQHPLQCTMEKD....
```

**Supplemental Figure 8. Multiple sequence alignment of ClpS homologues.** Each header gives a species abbreviation followed by the UniProt identifier: Mtb (*Mycobacterium tuberculosis*), Ma (*Mycobacteroides abscessus*), Ms (*Mycolicibacterium smegmatis*), Tp (*Tsukamurella paurometabola*), Cd (*Corynebacterium diphtheriae*), Gb (*Gordonia bronchialis*), Mav (*Mycobacterium avium*), Mk (*Mycobacterium kansasii*), Ml (*Mycobacterium leprae*), Mt (*Mycolicibacter terrae*), Mu (*Mycobacterium ulcerans*), Mc (*Mycobacteroides chelonae*), Na (*Nocardia asteroides*), Re (*Rhodococcus equi*), Sc (*Streptomyces coelicolor*), At (*Arabidopsis thaliana* ClpS1), Ec (*Escherichia coli*), Kp (*Klebsiella pneumoniae*), St (*Salmonella typhimurium*), Af (*Agrobacterium fabrum* ClpS2), and Cv (*Caulobacter vibrioides*).

**Supplemental Table 1. AF3 predictions of monomeric ClpS and AosR across seeds.** pTM values are listed for each seed.

| Protein | Seed | pTM |
| --- | --- | --- |
| ClpS | 1 | 0.71 |
| | 2 | 0.70 |
| | 3 | 0.70 |
| | 4 | 0.70 |
| | 5 | 0.71 |
| AosR | 1 | 0.81 |
| | 2 | 0.81 |
| | 3 | 0.82 |
| | 4 | 0.81 |
| | 5 | 0.80 |

**Supplemental Table 2. AF3 predictions of the ClpS-AosR complex across different stoichiometries, homologs, and unique seeds.** ipTM and pTM values are listed for each prediction.

| Stoichiometry (ClpS: AosR) | Seed | ipTM | pTM |
| --- | --- | --- | --- |
| 1:1 | 1 | 0.81 | 0.79 |
| | 2 | 0.80 | 0.79 |
| | 3 | 0.83 | 0.81 |
| | 4 | 0.79 | 0.78 |
| | 5 | 0.81 | 0.79 |
| 2:1 | 1 | 0.78 | 0.79 |
| | 2 | 0.75 | 0.76 |
| | 3 | 0.72 | 0.73 |
| | 4 | 0.65 | 0.67 |
| | 5 | 0.73 | 0.75 |
| 1:2 | 1 | 0.42 | 0.50 |
| | 2 | 0.42 | 0.50 |
| | 3 | 0.42 | 0.50 |
| | 4 | 0.42 | 0.51 |
| | 5 | 0.45 | 0.52 |
| 2:2 | 1 | 0.45 | 0.52 |
| | 2 | 0.44 | 0.50 |
| | 3 | 0.46 | 0.52 |
| | 4 | 0.45 | 0.51 |
| | 5 | 0.48 | 0.54 |

**Supplemental Table 3. Interface analysis of the predicted ClpS-AosR complex by the Protein Interfaces, Surfaces and Assemblies (PISA) server.** For each of the five AlphaFold3 models of the complex, the table lists the buried interface area, the predicted solvation free-energy gain upon complex formation ($\Delta G$), the P-value for each $\Delta G$, and the number of interchain hydrogen bonds that stabilize the interface. These per-model values are summarized as mean ± standard deviation in the main text.

| AF3 output structure | Interface area ($Å^2$) | $\Delta G$ (kJ/mol) | $\Delta G$ P-value | # H-bonds |
| --- | --- | --- | --- | --- |
| 0 | 1390 | -47.70 | 0.559 | 15 |
| 1 | 1390 | -47.28 | 0.560 | 16 |
| 2 | 1370 | -48.95 | 0.590 | 14 |
| 3 | 1430 | -45.61 | 0.620 | 14 |
| 4 | 1390 | -49.37 | 0.566 | 15 |

**Supplemental Table 4. Instrument parameters used to record Native MS spectra on a Synapt G2Si (Waters).**

| | |
| --- | --- |
| **Ion transmission** | |
| ESI capillary voltage | 1.0 kV |
| Cone voltage | 20 V |
| Source temperature | 30 ºC |
| Desolvation temperature | 175 ºC |
| Source offset | 80 |
| **Gas flow** | |
| Cone gas | 50 L/h |
| Desolvation gas | 600 L/h |
| Nebulizer gas | 6.5 Bar |
| Trap gas | 4 mL/min |
| **Collision energy** | |
| Trap collision energy | 0.0 |
| Transfer collision energy | 0.0 |
| **Trap DC** | |
| Entrance | 1.0 |
| Bias | 0.0 |
| Trap DC | -2.0 |
| Exit | 0.0 |
| **IMS DC** | |
| Entrance | -20 |
| Helium cell DC | 1.0 |
| Helium exit | -20 |
| Bias | 2.0 |
| Exit | 20 |
| **Transfer DC** | |
| Entrance | 5.0 |
| Exit | 15 |
| **Trap and transfer Triwave** | |
| Trap wave velocity | 300 m/s |
| Trap wave height | 0.5 V |
| Transfer wave velocity | 247 m/s |
| Transfer wave height | 0.2 V |
| **IMS Triwave** | |
| IMS wave velocity | 300 m/s |
| IMS wave height | 0.0 V |
| **Mobility trapping** | |
| Release time | 100 µs |
| Trap height | 15 V |
| Extract height | 0.0 V |

| **Pressures** | |
| --- | --- |
| Backing | 3.33e0 |
| Source | 8.46e-3 |
| Trap | 1.67e-2 |
| Helium | 3.89e-4 |
| IMS | 5.23e-4 |
| Transfer | 1.48e-2 |
| TOF | 1.29e-6 |

**Supplemental Table 5. Summary of HDX-MS experiment details.**

| | **apo-ClpS** | **apo-AosR** | **ClpS-AosR** |
|---|---|---|---|
| HDX reaction details | Final $D_2O$ concentration (v/v) = 80%, $pH_{corr}$ 7.5, RT | Final $D_2O$ concentration (v/v) = 80%, $pH_{corr}$ 7.5, RT | Final $D_2O$ concentration (v/v) = 80%, $pH_{corr}$ 7.5, RT |
| HDX time course (min) | 0.167, 1.0, 10, 100, 1000 | | |
| Undeuterated controls | 3 | | |
| Back-exchange | 33% | | |
| Number of peptides | 52 | 129 | N/A |
| Sequence coverage | 99.0% | 100.0% | N/A |
| Average peptide length/redundancy | Redundancy: 5.50 | Redundancy: 6.66 | N/A |

**Supplemental Table 6. AF3 predictions of *Mtb* AosR complexed with ClpS homologs across different species.** ipTM and pTM values are listed for each prediction.

| ClpS homolog/species | iPTM | PTM |
| --- | --- | --- |
| *E. coli* ClpS | 0.24 | 0.58 |
| *A. thaliana* ClpS1 | 0.27 | 0.56 |

**Supplemental Table 7. Structural homologs of *M. tuberculosis* ClpS.**

| Species | Protein | RMSD (Å) | Z-score | Function | PDB | Uniprot |
|---|---|---|---|---|---|---|
| *Mycobacterium smegmatis* | ClpS | 1.9 | 15.4 | Clp adaptor | 9AYN | A0R1X7 |
| *Arabidopsis thaliana* | ClpS1 | 1.6 | 13.2 | Clp adaptor | 7D34 | Q9SX29 |
| *Escherichia coli* | ClpS | 1.4 | 12.9 | Clp adaptor | 3O2B | P0A8Q6 |
| *Agrobacterium fabrum* | ClpS2 | 1.1 | 12.9 | Clp adaptor | 4YJX | Q8UD95 |
| *Caulobacter vibrioides* | ClpS | 1.1 | 12.7 | Clp adaptor | 3G3P | Q9A5I0 |
| *Escherichia coli* | RplL | 1.9 | 9.0 | ribosomes | 1CTF | P0A7K2 |
| *Mycobacterium tuberculosis* | RplL | 2.5 | 8.8 | ribosomes | 8YEQ | P9WHE2 |
| *Thermotoga maritima* | RplL | 3.1 | 8.4 | ribosomes | 1DD3 | P29396 |
| *Pseudomonas aeruginosa* | FtsI | 3.0 | 6.1 | cell wall | 4KQQ | G3XD46 |
| *Streptococcus pneumoniae* | PbpX | 5.0 | 5.4 | cell wall | 1RP5 | P14677 |
| *Lactiplantibacillus plantarum* | LarC | 2.5 | 4.8 | nickel chelatase | 6BWO | F9UST1 |
| *Staphylococcus aureus* | Pbp1 | 6.1 | 4.7 | cell wall | 5TRO | A0A0H2WVW5 |
| *Sus scrofa* | CBP1 | 2.7 | 4.3 | M14 peptidase | 1NSA | P09955 |
| *Homo sapiens* | CBP1 | 3.3 | 4.3 | M14 peptidase | 1KWM | P15086 |
| *Klebsiella pneumoniae* | MzrA | 2.3 | 4.1 | signal transduction | 4PWU | A6TED5 |
